# Integrating metabolic engineering and computational modelling of carbon partitioning at the PGAM-PirC valve and PHB sink for increased succinate excretion in S*ynechocystis* sp. PCC 6803

**DOI:** 10.64898/2026.12.13.773200

**Authors:** Nathalie Sofie Becker, Alejandro León-Ramírez, Daniel Miller, Andreas Kulik, Arianna Zini, Katharina Gutbrod, Peter Dörmann, Nadine Töpfer, Karl Forchhammer

**Affiliations:** Interfaculty Institute for Microbiology and Infection Medicine, Department of Organismic Interactions, Eberhard Karls University Tübingen, Tübingen, Germany; Institute for Plant Sciences, Metabolic Reconstruction and Flux Modelling, Cluster of Excellence on Plant Sciences (CEPLAS), University of Cologne, Cologne, Germany; Interfaculty Institute of Microbiology and Infection Medicine, Department of Microbial Bioactive Compounds, Eberhard Karls University Tübingen, Tübingen, Germany; Institute of Molecular Physiology and Biotechnology of Plants (IMBIO), University of Bonn, Germany

**Keywords:** cyanobacteria, carbon flux, metabolic engineering, nitrogen starvation, overflow metabolism, metabolic modelling

## Abstract

**Background:** Cyanobacteria are promising hosts for light-driven production of organic acids from CO_2_, which are excreted under nitrogen starvation. However, most of the carbon is channeled into storage compounds rather than into excreted products in *Synechocystis* sp. PCC 6803. We aimed to combine carbon sink blocking with metabolic engineering of the phosphoglycerate mutase PGAM, a key enzyme in carbon flux regulation, to direct carbon flux into excretion of valuable metabolites, such as succinate.

**Methods:** We combined metabolic engineering of 7-day nitrogen-starved *Synechocystis* cells with data-integrative modelling. Therefore, the levels of the carbon sinks glycogen and polyhydroxybutyrate (PHB) and the concentration of excreted metabolites were quantified in carbon sink-altered mutants as well as metabolically engineered PGAM strains. The resulting data were used to constrain a genome-scale metabolic model of *Synechocystis* and predict internal fluxes and excretion rates in each strain.

**Results:** Blocking the PHB sink by deleting the last two biosynthetic enzymes (Δ*phaEC*) triggered overflow metabolism under nitrogen starvation, with higher predicted flux through the PGAM valve. A mutant lacking the first two PHB biosynthetic enzymes (Δ*phaAB*) showed WT-like behavior, suggesting feedback regulation. Moreover, compared to the WT, more carbon was directed toward membrane fatty acid synthesis in Δ*phaEC* and in the mutant lacking PirC (Δ*pirC*), a PGAM inhibitor. This suggests that membrane fatty acid synthesis could serve as another carbon sink. Combining PHB blockage with PGAM overexpression enabled overcoming inhibition by PirC, opening the regulatory valve that controls carbon flow into lower glycolysis. Genome-scale metabolic model simulations indicated that higher excretion of the engineered strains did not require greater energy supply. Instead, it was compatible with a redistribution of intracellular carbon, which requires a higher flux through PGAM. The highest succinate excretion in nitrogen down-shift was achieved by combining overexpression of a C-terminus-deleted PGAM variant with *phaEC* deletion, while a nitrogen fade-out cultivation strategy achieved ∼14 mg/L succinate.

**Conclusion:** This study shows that succinate excretion depends on how carbon is partitioned between storage, growth, and excretion, and that this partitioning can be shifted by combining genetic and cultivation strategies to improve the performance of green-cell producer strains such as *Synechocystis*.

## 1 Introduction

The demand for CO_2_-neutral production is increasing. The ability to use photosynthesis to convert CO_2_ into valuable chemicals makes cyanobacteria suitable candidates as green cell factories. Accordingly, several studies have examined the potential of cyanobacteria to produce bioproducts for various applications, including platform and specialty chemicals, nutritional supplements, bioactive compounds for medicine, and biopolymers and bioplastics for biotechnological applications (see Zymanczyk-Duda et al. (2022) for a review). Metabolic engineering can enhance bioproduct yields, however, metabolic fluxes are tightly regulated, and altering pathways may lead to feedback reactions, unwanted rerouting, and compensatory adaptation. This highlights the need for a thorough understanding of the metabolism and its regulation. Previous studies have shown that genetic modifications of carbon metabolism can lead to the excretion of metabolites from the cell, thus enhancing product yields (Gründel et al., 2012; Damrow et al., 2016; Cano et al., 2018; Alford et al., 2025).

Among the most excreted metabolites from *Synechocystis* is succinate, which is of great interest to the chemical industry as one of the twelve chemical building blocks and as precursor of adipic acid, 1,4-butanediol, and other four-carbon chemicals (see Choi et al. (2015) for a review). These compounds have a wide range of applications in the production of pharmaceuticals, cosmetics, solvents, and plasticizers, which explains the high demand for succinate. Succinate production has been widely studied in various organisms, such as *Saccharomyces cerevisiae* and *Escherichia coli* (see Ahn et al. (2016) for a review). Although cyanobacteria are not yet competitive with other organisms in this regard (Osanai et al., 2015; Hasunuma et al., 2016; Mock et al., 2020; Durall et al., 2021), the potential of photoautotrophic organisms remains considerable, taking their carbon-negative footprint into account.

The model organism *Synechocystis* sp. PCC 6803 (hereafter *Synechocystis*) is particularly suitable as green cell factory because a genetic toolkit is already available and its metabolism has been well characterized (see Doello et al. (2026) for review). In response to nitrogen starvation, *Synechocystis* undergoes an acclimation process termed chlorosis. During chlorosis, the photosynthetic apparatus is broken down, thylakoid membranes are degraded, and overall metabolism is strongly tuned down, finally resulting in long-living persister cells (Forchhammer and Schwarz, 2019). Immediately upon nitrogen starvation, the levels of 2-oxoglutarate (2-OG) increase, which is sensed by the P_II_ protein, the master regulator of carbon/nitrogen sensing. In nutrient-replete conditions, P_II_ forms complexes with a variety of unicellular proteins, including the small proteins PipX (P_II_-interacting protein X) and PirC (Sll0944, P_II_-interacting regulator of carbon metabolism, also termed CrfA) (Espinosa et al., 2006; Muro-Pastor et al., 2020; Orthwein et al., 2021). Binding of 2-OG to P_II_ under nitrogen-limiting conditions leads to the release of PipX from the P_II_-PipX complex, enabling PipX to form a complex with the global nitrogen regulator NtcA and 2-OG (reviewed in Forchhammer et al. (2022)). In this complex, NtcA activates the transcription of numerous genes, including *pirC*, and several genes encoding nitrogen assimilation factors (Giner-Lamia et al., 2017). Moreover, when complexed with 2-OG, P_II_ also releases PirC, which binds to the 2,3-bisphosphate-independent phosphoglycerate mutase (PGAM) and inhibits its activity (Orthwein et al., 2021). PGAM converts the fraction of 3-phosphoglycerate that constitutes the net output of CO_2_ fixation into 2-phosphoglycerate, directing the carbon flow toward the TCA cycle and anabolic pathways, mostly required for amino acid and fatty acid biosynthesis. Its inhibition during nitrogen starvation causes downregulation of the carbon flux toward lower glycolysis, while stimulating the accumulation of the storage polymer glycogen (Muro-Pastor et al., 2020; Orthwein et al., 2021).

When a combined nitrogen source becomes available again, cells resuscitate within two days, following a highly organized genetically encoded program (review by Neumann et al. (2021)). Rapid glycogen catabolism provides energy and carbon skeletons during resuscitation. However, glycogen is also required to maintain the viability of chlorotic cells. Therefore, slow glycogen turnover releases glucose-6-phosphate that enters glycolytic pathways (Doello et al., 2022), with the intermediate acetyl-CoA being finally converted into the carbon storage polymer polyhydroxybutyrate (PHB) (Osanai et al., 2014; Koch et al., 2019).

Strains unable to form glycogen, e.g., through the deletion of the glucose-1-phosphate adenylyltransferase (GlgC), cannot undergo and survive chlorosis (Gründel et al., 2012; Carrieri et al., 2017). Displaying a so-called non-bleaching phenotype, they do not follow the color change from green to yellow observed in the WT in chlorosis, but stay green for several days, until they turn white and die eventually (Schwarz and Forchhammer, 2005; Gründel et al., 2012). Furthermore, due to the lack of this carbon/energy sink under nitrogen depletion, the *glgC* deletion mutant excretes several organic acids, such as pyruvate, 2-OG, succinate, and malate, a process termed overflow metabolism (Gründel et al., 2012; Alford et al., 2025). Glycogen storage is therefore essential for enduring and recovering from this arrest (Gründel et al., 2012).

PHB, on the other hand, is not essential for *Synechocystis* to undergo or resuscitate from chlorosis, and glycogen content is not altered in mutants lacking PHB synthesis (Klotz et al., 2016; Koch et al., 2019). Although metabolic overflow in PHB-deficient strains has been suggested, it has not yet been investigated. Whether the deletion of the carbon sink PHB can redirect the carbon flux toward excreted products remains to be investigated.

Our previous studies demonstrated that PGAM together with its inhibitor PirC represents a tunable valve for metabolic engineering. Deletion of *pirC* triggers the excretion of pyruvate, 2-OG, and succinate in 7-day nitrogen-starved cells, while biomass and glycogen formation are reduced and more PHB accumulates (Becker et al., 2026). Consistent with the role of PirC as PGAM inhibitor, PGAM overexpression on a replicative plasmid phenocopies deletion of *pirC*, while combining *pirC* deletion with PGAM overexpression does not further increase metabolite excretion under nitrogen starvation (Becker et al., 2026). Not only the abundance of PGAM can alter carbon flow, but also post-translational modifications. Compared to other PGAMs, the cyanobacterial enzyme has a 17-amino-acid-long extended C-terminus (Orthwein et al., 2025). A PGAM variant lacking the C-terminus (PGAMΔCT) is more active and less inhibited by PirC *in vitro*. Furthermore, substituting the native PGAM in the genome with the PGAMΔCT variant led to higher PHB content during nitrogen starvation (Orthwein et al., 2025).

While physiological measurements confirm overall phenotypic shifts at the PGAM valve, they provide only limited insight into how metabolic fluxes are redistributed within the network. Genome-scale metabolic models bridge this gap by systematically characterizing intracellular metabolic states. Over the past few decades, several metabolic models of *Synechocystis* have been developed to analyze metabolic capacity and resource allocation under genetic perturbations, yielding insights into the complexity of cellular metabolism (Jablonsky et al., 2016; Sarkar et al., 2019; Andrews et al., 2024). Integrating quantitative experimental constraints with these models serves as a powerful approach to elucidate internal carbon routes and guide metabolic engineering strategies (Knoop et al., 2013; Nogales et al., 2013; Höper et al., 2024).

The aim of this study was to create metabolic states with an open PirC-PGAM valve (high PGAM activity, termed PGAM-ON state) to redirect carbon flux in lower glycolysis toward valuable products such as succinate. To this end, mutants with altered carbon flux were used as genetic backgrounds to further promote excretion. A genome-scale metabolic model (Andrews et al., 2024), constrained by the measured growth and excretion rates, was used to investigate the internal flux redistribution in the engineered strains. The simulations indicate that the higher excretion of the engineered strains does not require a greater energy supply but is compatible with a redistribution of intracellular carbon through PGAM. We show that combining a blockage of the last step of PHB synthesis with overexpression of PGAMΔCT increases the carbon flux into succinate excretion to ∼14 mg/L, achieving 22-fold higher succinate concentration than the WT under nitrogen fade-out cultivation.

## 2 Materials and Methods

### 2.1 Strains and growth conditions

Cultivation of *Synechocystis* sp. PCC 6803 was performed in BG_11_ medium (Rippka et al., 1979). For experiments, 50 mL cultures were adjusted to an optical density (OD_750_) of 0.4 and maintained under ambient CO_2_ at 28°C, under continuous illumination (∼70–80 µmol photons m^-2^ s^-1^) and shaking at 125 rpm. For BG_11_ agar plates, the medium was supplemented with 20 mM sodium tris-(hydroxymethyl)-ethyl phosphonate buffer (pH 8.2) and 1.5% Bacto agar. When required, appropriate antibiotics were added to pre-cultures. For nitrogen depletion experiments, pre-cultures were grown in BG_11_ medium to an OD_750_ of 0.6–1.0. For nitrogen down-shift experiments, pre-cultures were then washed three times with nitrogen-free BG_11_ medium (BG_11_^0^) and further cultivated under these conditions. For nitrogen fade-out experiments based on Zini et al. (2026), pre-cultures were centrifuged and resuspended in BG_11_^0^. After adjusting the OD_750_ to 0.2, 3 mM NaNO_3_ was added to each culture and cultivation was started.

*Escherichia coli* (*E. coli*) strains were cultured in LB medium or on LB agar plates (10 g/L NaCl, 10 g/L tryptone, 5 g/L yeast extract) at 37 °C, supplemented with the appropriate antibiotic when required.

### 2.2 Genetic engineering

All plasmids used and generated in this study are given in Supplementary Table S1, while the obtained recombinant strains are listed in Supplementary Table S2. To construct the pSEVA451-P*_J23101_*::*pgam* plasmid, Gibson Assembly was used (Gibson et al., 2009). DNA amplification was performed using the Q5 High-Fidelity DNA Polymerase (NEB) (primer NB042/045/046/047) and the pSEVA451 plasmid or pNB204 as template. For purification of PCR-products and plasmid isolation from *E. coli*, the Monarch^®^ DNA Gel Extraction Kit and Monarch^®^ Plasmid Miniprep Kit (NEB) were used, respectively. For the construction of the plasmids pSEVA451-P*_J23119_*::*pgam* and plasmid pSEVA451-P*_J23101/119_*::*pgam*ΔCT, the Q5 Site-Directed Mutagenesis Kit (NEB) (NB075/076 or NB083/084, respectively) was used. Plasmids were checked via sequencing (Eurofins Genomics, Ebersberg, Germany).

The plasmids were introduced into *Synechocystis* via electroporation as described previously (Becker et al., 2026).

For the construction of Δ*phaEC*_*pgam*ΔCT*_g_*, plasmid pTO106 was introduced into Δ*phaEC* using natural competence.

### 2.3 Immunoblotting

Immunoblotting with PGAM and PirC antiserum was done as recently described by Becker et al. (2026).

### 2.4 Metabolic profiling

#### 2.4.1 Glycogen quantification

For glycogen quantification, a colorimetric assay with *o*-dianisidine was used as recently described by Alford et al. (2025).

#### 2.4.2 PHB quantification

PHB quantification was performed with HPLC analysis as described by Fink et al. (2025), with the minor change that 5–10 mL cell cultures were harvested and cell pellets were dried at 60 °C until the supernatant evaporated.

#### 2.4.3 Quantification of extracellular pyruvate, 2-OG and succinate with HPLC-MS

Extracellular pyruvate, 2-oxoglutarate and succinate concentrations from cell-free supernatant were analyzed using MS-HPLC as described previously (Alford et al., 2025). As standard, 0.01, 0.05 and 0.1 mM of sodium pyruvate (C_3_H_3_NaO_3_, Sigma-Aldrich), sodium succinate dibasic hexahydrate (NaOOCCH_2_CH_2_COONa · 6 H_2_O, Sigma-Aldrich) and α-ketoglutaric acid disodium salt hydrate (C_5_H_4_O_5_Na_2_· xH_2_O, Fluka Analytical) were used.

#### 2.4.4 Quantification of extracellular acetate and lactate with anion-exchange chromatography

Extracellular acetate and lactate from cell culture supernatant were quantified by anion exchange chromatography on a Metrohm 930 Compact IC Flex equipped with an 863 Compact Autosampler (Metrohm, Herisau, Switzerland). Separation was performed on a Metrosep A Supp 19 column (150 × 4.0 mm; 6.01034.420), protected by a Metrosep A Supp 19 Guard/4.0 precolumn (6.01034.500) and a Metrosep RP2 Guard/3.5 (6.1011.030).

Isocratic elution was carried out with a carbonate buffer (8.0 mmol/L Na₂CO₃, 0.25 mmol/L NaHCO₃) at a flow rate of 0.7 mL/min and ambient column temperature. Analytes were detected by conductivity after chemical suppression, using 250 mmol/L H₃PO₄ as suppressor regenerant. The autosampler syringe was flushed with methanol between injections. Concentrations were determined by external calibration with a concentration range from 1 to 20 mg/L.

#### 2.4.5 Quantification of membrane lipids

For quantifying membrane lipids, samples were taken and analyzed as described by Shajil Das et al. (2026). Cell numbers were calculated from OD_750_, assuming that an OD_750_ of 1 corresponds to 1.6 10^8^ cells per mL.

### 2.5 Constraint-based modeling and flux analysis

To predict metabolic flux distributions during nitrogen starvation, we used the genome-scale metabolic model iSynCJ816* of *Synechocystis* sp. PCC 6803 (Andrews et al., 2024). Growth was restricted to photoautotrophic conditions by disabling glucose uptake, while photon uptake remained unrestricted. Nitrogen starvation was simulated by blocking nitrate and urea uptake. Since the model requires some nitrogen to produce biomass at the measured growth rate, minimal NH_4_^+^ uptake was allowed, to mimic intracellular nitrogen remobilization. As in Andrews et al. (2024), light reactions were constrained to reproduce experimental observations of Mehler activity (Allahverdiyeva et al., 2011), superoxide formation at each photosystem (Knoop et al., 2013), and basal respiratory flux through the cytochrome oxidases (Helman et al., 2005).

Intracellular fluxes were computed by parsimonious flux balance analysis (pFBA; Lewis et al. (2010)). This method fixes the optimum value of the objective, here the measured biomass growth rate *v_biomass_^exp^*, and then minimizes the sum of absolute fluxes as a proxy for minimal enzyme investment:

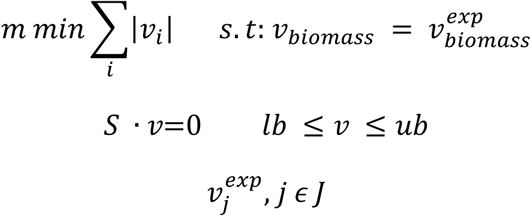

where *S* is the stoichiometric matrix, *v* the vector of all reaction fluxes, *lb* and *ub* the lower and upper flux bounds and *J* the set of experimentally constrained reactions with measured rates *v_j_^exp^* for biomass, pyruvate, succinate, 2-oxoglutarate, glycogen and PHB. Models were built and analyzed using COBRApy (Ebrahim et al., 2013) in Python 3.7.10, with Gurobi (Gurobi Optimization, 2024) as the solver.

Gene deletions were implemented by setting the bounds of the corresponding reactions to zero: PHB synthase (PHBS_syn_1_TG) for Δ*phaEC*, acetyl-CoA acetyltransferase and acetoacetyl-CoA reductase (ACACT1r, AACOAR_syn) for Δ*phaAB*, and glucose-1-phosphate adenylyltransferase (GLGC) for Δ*glgC*. Double mutants combined the respective deletions. Because Δ*pirC* and the PGAM overexpression variants cannot explicitly be represented in the stoichiometric model, their effects were accounted for through the experimentally derived strain-specific constraints described below.

All strain-specific models were constrained with the experimental data described in Sections 2.4.1– 2.4.3, using the mean of independent biological replicates for each strain (Supplementary File 2).

For metabolites measured per OD_750_ (pyruvate, succinate, 2-oxoglutarate, and glycogen), OD_750_ was converted to cell dry weight using a factor of 0.22 g CDW L^-1^ OD_750_^-1^ based on experimental data.

PHB content was taken directly as a percentage of dry weight, and values below 1%, which lie below the quantification limit of the assay, were set to zero. The growth rate was calculated as the slope of a linear regression of OD_750_ against time over days 0–7, divided by the OD_750_ at day 7. Because biomass formation is irreversible in the model, negative net growth rates(Δ*glgC*) were set to zero.

For each strain, the resulting mean rates were used to fix the flux through the biomass reaction, the exchange reactions of pyruvate, succinate, and 2-oxoglutarate, and sink reactions for glycogen and PHB, which allow accumulation without degradation or export. The model constraints, reaction definitions, experimental data integration, and the code required to reproduce the analyses presented in this study are available in the GitHub repository https://github.com/Toepfer-Lab/PGAM-PirC-Synechocystis.

### 2.6 PGAM phenotypic space

To explore how much PGAM flux is needed to support a given carbon allocation, we mapped the minimum PGAM flux across a two-dimensional space defined by glycogen flux and total downstream carbon overflow. Overflow was defined as the carbon exported as pyruvate (3 C), succinate (4 C), 2-oxoglutarate (5 C) and PHB (as 3-hydroxybutyrate units, 4 C), with each product weighted by its number of carbons. Uptake of HCO₃⁻, NH₄⁺ and photons was limited to the maximum values observed across the strains, and the growth rate was fixed to the mean of the growing strains (0.00254 h⁻¹). For each combination of glycogen flux and overflow, we calculated the lowest PGAM flux compatible with the constraints using flux variability analysis (FVA; Mahadevan and Schilling (2003)). Combinations that the model could not support are shown as infeasible and each strain was placed in space according to the glycogen flux and overflow carbon of its own pFBA solution.

### 2.7 Maximum succinate production per strain

To estimate how far each strain is from its theoretical succinate excretion capacity, we calculated the maximum succinate export rate that a given strain could sustain, given a previously calculated uptake rate for HCO₃⁻ and photons required to achieve the measured growth rates. All other reactions were left unconstrained, so that the carbon taken up could be freely allocated to succinate. The succinate export reaction was then maximized using flux balance analysis (FBA; Orth et al. (2010)). Fluxes in µmol gCDW⁻¹ h⁻¹ were converted to mg L⁻¹ using the CDW/OD₇₅₀ factor of 0.22 g L⁻¹ and the mean OD₇₅₀ at day 7 of each strain, assuming the specific excretion rate remained constant over the 7-day period.

### 2.8 Data analysis, visualization, and software

During the preparation of this manuscript, the author used Claude (Claude Opus 5.5, Anthropic) to improve visualization of simulation results. All output was reviewed and edited by the author, who takes full responsibility for the content in this work.

Graphs were generated, and statistical analyzes with at least three biological replicates were performed using GraphPad Prism version 11.0.2 for Windows (https://graphpad.com).

For illustration, Inkscape (v1.4.4., https://inkscape.org), biorender (https://www.biorender.com/) and draw.io (v30.2.6, https://www.drawio.com/) were used.

## 3 Results

### 3.1 Closing glycogen or PHB sink increases metabolite excretion

We have previously shown that PGAM overexpression cannot increase metabolite excretion further in the Δ*pirC* background, even if PGAM is no longer inhibited by PirC (Becker et al., 2026). Building on this study, we aimed to find a suitable background strain with enhanced metabolite excretion, achieved through the deletion of the carbon sinks glycogen or polyhydroxybutyrate (PHB) to subsequently combine it with PGAM overexpression. We therefore tested the Δ*glgC* mutant, which is impaired in glycogen synthesis and has been shown to excrete more metabolites during nitrogen starvation (Gründel et al., 2012), as well as the Δ*phaAB* and Δ*phaEC* mutants, which are both unable to produce PHB (see Figure 1).

**Figure 1.**
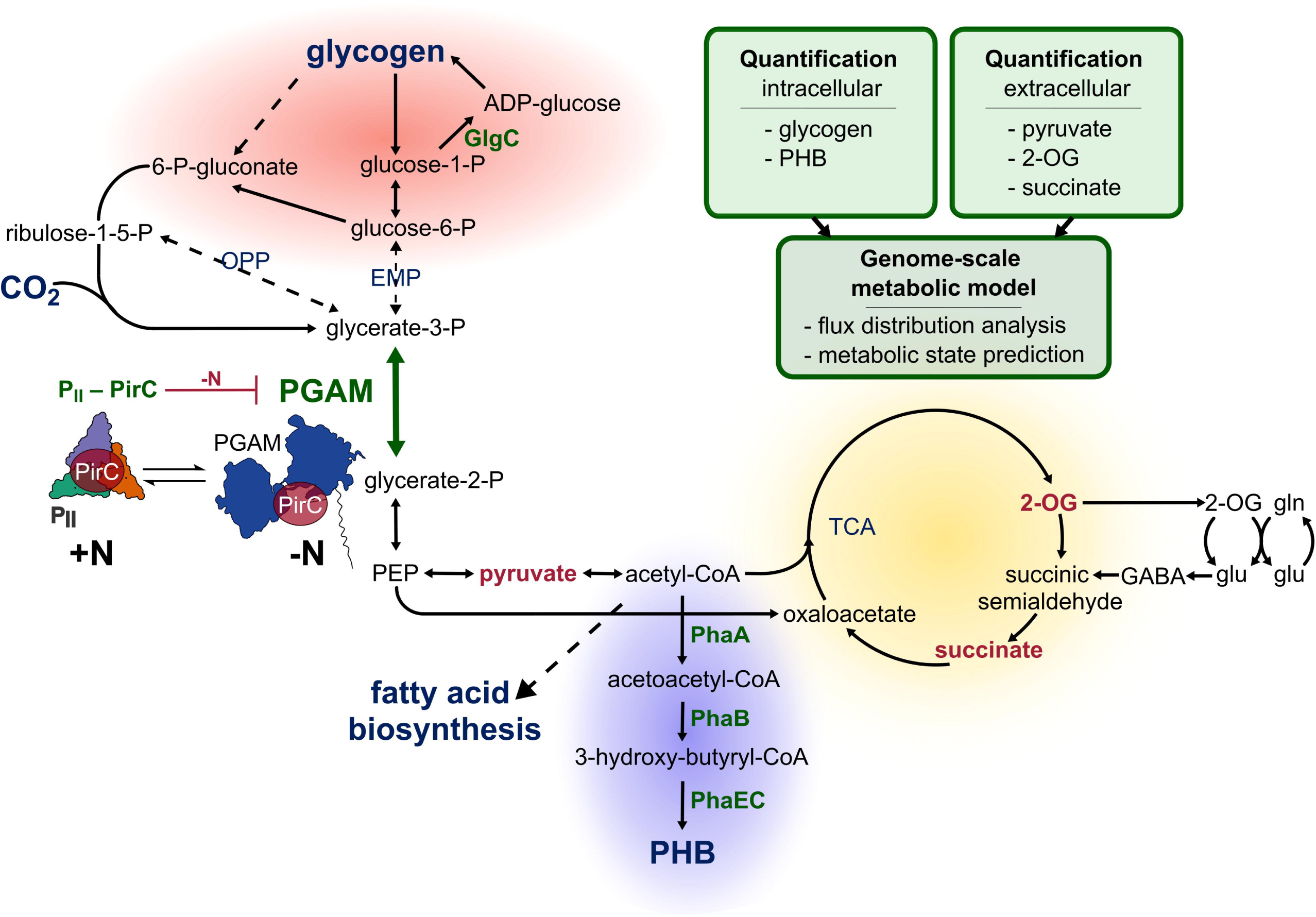
Scheme of the metabolic flow. In this study, we used experimental data from glycogen, PHB, and extracellular metabolite (pyruvate, 2-OG and succinate) quantification and data-integrative modeling to study altered carbon flow in *Synechocystis*. 2-OG: 2-oxoglutarate; EMP: Embden-Meyerhof-Parnas pathway; GABA: γ-aminobutyric acid; gln: glutamine; glu: glutamate; OPP: oxidative pentose phosphate pathway; PEP: phosphoenolpyruvate; PGAM: 2,3-bisphosphoglycerate-independent phosphoglycerate mutase; PHB: polyhydroxybutyrate; PirC: P_II_-interacting regulator of carbon metabolism; TCA: tricarboxylic acid cycle.

To analyze the excretion of pyruvate, 2-OG, and succinate, cell cultures in exponential phase were shifted to nitrate-free medium (BG_11_^0^) and adjusted to an optical density (OD _750_) of 0.4. After seven days under nitrogen starvation and continuous light, glycogen, PHB, and extracellular metabolites were quantified (Figure 2A).

**Figure 2.**
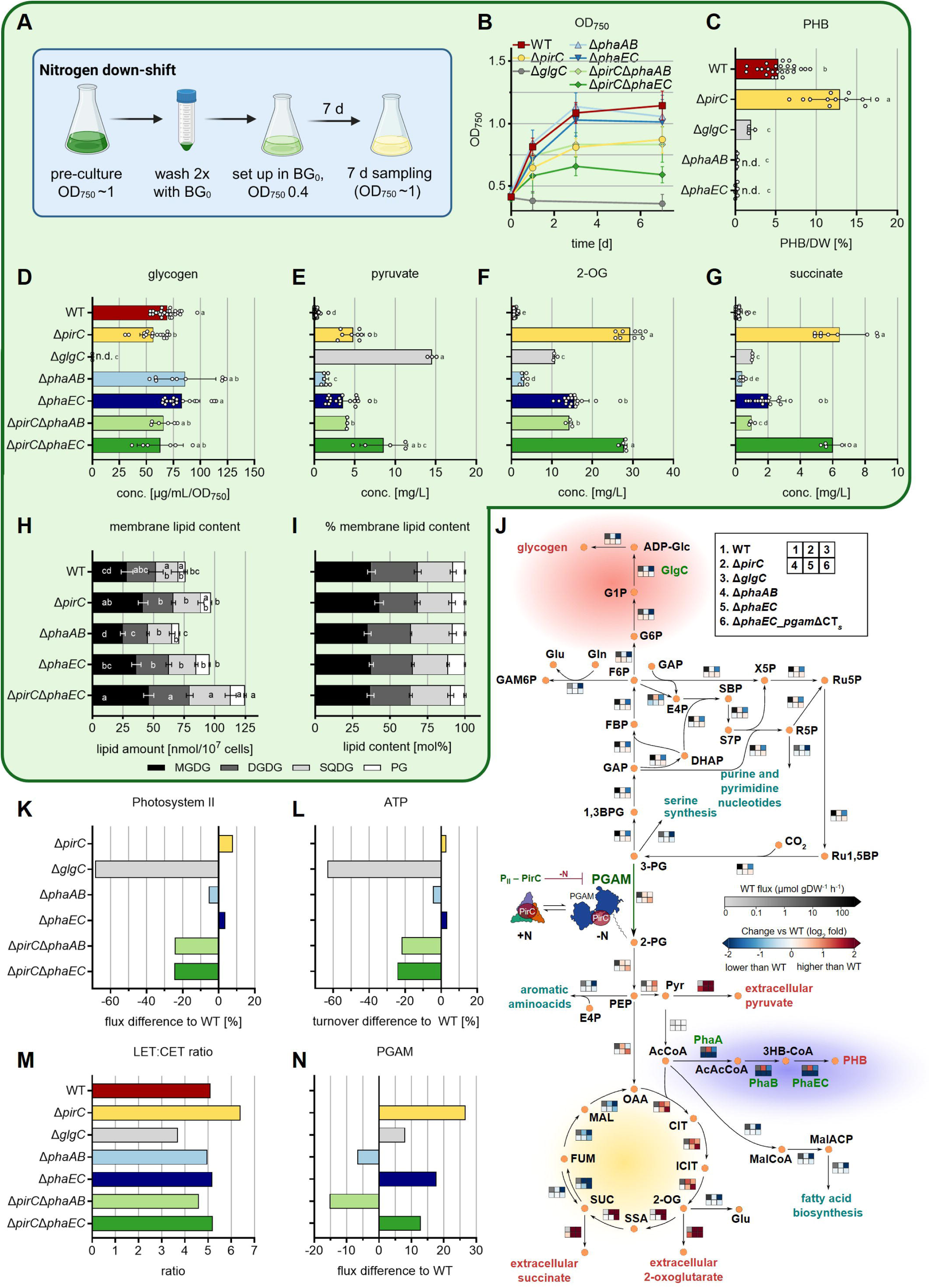
Opening and blocking carbon routes increased metabolite excretion in nitrogen-starved cells. (A) Schematic workflow of the nitrogen down-shift experiment. Cell cultures were shifted to nitrate-free medium, adjusted to OD_750_ 0.4, and cultivated under shaking and continuous light. Optical density was monitored over time under nitrogen starvation (B). After 7 d of nitrogen starvation, PHB (C), glycogen (D), and select extracellular metabolites (E–G) were quantified, as well as the membrane lipid content (H, I). Statistical analysis for the experimental data was performed using the Brown-Forsythe and Welch ANOVA with Dunnett’s T3 multiple comparisons test. Groups sharing the same letter are not significantly different (*P* < 0.05). (J) Simulated flux map of central carbon metabolism. Fluxes were predicted using a Synechocystis genome-scale model constrained by the measured growth and excretion rates. Each reaction is represented by six boxes, arranged as shown in the key: 1: WT; 2: Δ*pirC*; 3: Δ*glgC*; 4: Δ*phaAB*; 5: Δ*phaEC*; 6: Δ*phaEC_pgam*ΔCT_s_. The WT box shows the absolute flux (grey scale, µmol gDW⁻¹ h⁻¹) and the other boxes show the change relative to WT as log₂ fold change (red, higher than WT; blue, lower than WT). (K–N) Predicted metabolic fluxes for PGAM, photosystem II, ATP turnover and LET:CET ratio. 1,3BPG: 1,3-bisphosphoglycerate; 2-OG: 2-oxoglutarate; 3HB-CoA: 3-hydroxybutyryl-CoA; AcAcCoA: acetoacetyl-CoA; AcCoA: acetyl-CoA; CIT: citrate; DHAP: dihydroxyacetone phosphate; DW: dry weight; E4P: erythrose-4-P; F6P: fructose-6-P; FBP: fructose-1,6-BP; FUM: fumarate; G1P: glucose-1-P; G6P: glucose-6-P; GAP: glyceraldehyde-3-P; Glc: glucose; GlcN6P: glucosamine-6-P; Gln: glutamine; Glu: glutamate; ICIT: isocitrate; MAL: malate; MalACP: malonyl-acyl carrier protein; MalCoA: malonyl-CoA; OAA: oxaloacetate; PEP: phosphoenolpyruvate; PG: phosphoglycerate; Pyr: pyruvate; Ru1,5BP: ribulose-1,5-BP; Ru5P: ribulose-5-P; SBP: sedoheptulose-1,7-BP; SSA: succinic semialdehyde; SUC: succinate; X5P: xylulose-5-P; P: phosphate; BP: bisphosphate.

The glycogen synthesis-deficient Δ*glgC* mutant stopped growing immediately upon nitrogen depletion (Figure 2B). As expected, little PHB and no glycogen accumulation was observed in this mutant (Figure 2C, D), while excretion of pyruvate was high, but the succinate concentration was only 1 mg/L (Figure 2E–G). Therefore, the mutant is not suited as a producer strain due to its poor fitness, low biomass accumulation and succinate excretion under nitrogen starvation (Gründel et al., 2012).

More surprising was the behavior of the strains unable to produce PHB (Δ*phaAB* and Δ*phaEC*). Both strains showed the same biomass accumulation as the WT following nitrogen depletion (Figure 2B). Interestingly, the Δ*phaEC* mutant, in which the last step of PHB synthesis is impaired, showed an increased excretion of the tested metabolites, while the Δ*phaAB* mutant, in which the first two steps of PHB synthesis are impaired, showed WT behavior (Figure 2E–G). Intriguingly, the double mutant Δ*pirC*Δ*phaAB*, excreted lower amounts of metabolites than the Δ*pirC* mutant. In contrast, the double mutant Δ*pirC*Δ*phaEC* had the highest excretion per OD-normalized succinate excretion and reached the same volumetric amount of succinate as the Δ*pirC* mutant in total (∼5.5 mg/L) (Figure 2G). Nonetheless, as observed in the Δ*glgC* mutant, biomass remained low in the double mutant strain under nitrogen starvation (Figure 2B). Similar to Δ*glgC*, the Δ*pirC* strain failed to accumulate glycogen but accumulated PHB, while Δ*phaAB* and Δ*phaEC* and derivative strains exhibited similar glycogen levels to the WT but no PHB accumulation, as expected (Figure 2C, D).

Why the *phaAB* mutation resulted in WT-like metabolite excretion and reduced excretion in the *pirC* background remains unclear but may indicate alternative carbon escape routes resulting from this mutation. One possible alternative route is the excretion of acetate or lactate, since the deletion of *phaAB* blocks PHB synthesis directly at the level of acetyl-CoA. However, based on our quantification method, neither acetate nor lactate could be detected and remained below the threshold of 1 mg/L. A further possible route starting from acetyl-CoA is fatty acid synthesis. To test this, we quantified the amount of membrane lipids, namely the two galactolipids monogalactosyldiacylglycerol (MGDG) and digalactosyldiacylglycerol (DGDG), the sulfolipid sulfoquinovosyldiacylglycerol (SQDG), and the phospholipid phosphatidylglycerol (PG), in cells after 7 d of nitrogen starvation. Because thylakoid membranes are only partially degraded at this stage of chlorosis (Kobayashi et al., 2020), the data represent thylakoid and other cellular membranes combined. The percentage distribution of the lipid classes did not differ among the tested strains (Figure 2I). Regarding the total membrane lipid amount, the Δ*phaAB* strain did not differ from the WT, which matches its WT-like metabolite excretion (Figure 2H). In contrast, in the higher-excreting strains Δ*pirC*, Δ*phaEC* and Δ*pirC*Δ*phaEC*, the total amount of membrane lipids increased (1.3-fold for the single mutants, 1.6-fold for the double mutant, relative to the WT). MGDG and DGDG were significantly higher in the Δ*pirC*, Δ*phaEC* and Δ*pirC*Δ*phaEC* strains than in the Δ*phaAB* strain (Figure 2H). These data suggest another carbon outlet toward fatty acid synthesis, which appears not to be used in the Δ*phaAB* mutant for poorly understood reasons.

To examine how the metabolism of each strain supports the observed phenotypes, we constrained the genome-scale metabolic model iSynCJ816* of *Synechocystis* sp. PCC 6803 (Andrews et al., 2024) using the measured growth rates and metabolite concentrations to predict internal and exchange fluxes. The resulting flux distributions (Figure 2J) illustrate how carbon is partitioned among glycogen and PHB storage, biomass synthesis, and the production of extracellular metabolites in each strain. Compared with the WT, the strains Δ*pirC*, Δ*glgC* and Δ*phaEC* showed increased excretion of pyruvate, 2-oxoglutarate, and succinate, showing a higher flux through the oxidative branch of the TCA cycle. In Δ*glgC*, fluxes towards biomass precursors, including amino acids, nucleotides, and fatty acids, were markedly lower than in the WT, explaining the observed high levels of metabolite excretion.

To determine whether these differences in carbon allocation are also linked to photosynthetic activity, we next examined the simulated photosynthetic electron flow (Figure 2K–M). The single mutants Δ*phaAB*, Δ*phaEC*, and the Δ*pirC* strain maintained photosystem II fluxes and ATP turnover within ±8% of WT levels, whereas both double mutants showed reductions of 21–25%, and the Δ*glgC* mutant exhibited a reduction of 63–68% (Figure 2K, L). The distribution of electrons between photosynthetic pathways also differed among strains. Linear electron transport (LET) was quantified as the electron flux entering the plastoquinone pool from photosystem II, whereas cyclic electron transport (CET) was represented by the electron flux returned to the plastoquinone pool by NAD(P)H dehydrogenase and ferredoxin:quinone reductase. In WT, LET exceeded CET 4.4-fold and this difference increased to 5.7-fold in the Δ*pirC* mutant and decreased to 2.9-fold in the Δ*glgC* strain, while the remaining strains stayed close to WT levels (Figure 2M). PGAM flux was highest in the Δ*pirC* and Δ*phaEC* strains, increasing by 27% and 18% relative to WT, respectively. In contrast, the lowest PGAM fluxes were observed in the Δ*phaAB* and Δ*pirC*Δ*phaAB* strains, decreasing by 7% and 15% relative to WT, respectively (Figure 2N).

Overall, the experimental and modelling results identify Δ*phaEC* as the most suitable producer strain and the best candidate for further modification. Although Δ*glgC* and the Δ*pirC*Δ*phaEC* double mutant showed high specific succinate excretion at small scale, both accumulated little biomass under nitrogen starvation, which lowered the overall pathway flux and the volumetric succinate concentration, making them unsuitable for upscaling. This agrees with the reduced photosynthetic electron flow predicted for these strains.

### 3.2 PGAM(ΔCT) overexpression in Δ*phaEC* background alters carbon flux

Having identified the Δ*phaEC* mutant as the most suitable chassis to further increase metabolite excretion, we overexpressed PGAM in the Δ*phaEC* background using two different promoters (J23101 – moderate, J23119 – strong, BioBricks BBa) as described in Becker et al. (2026), resulting in the strains Δ*phaEC*_*pgam_m_* (moderate) and Δ*phaEC*_*pgam_s_* (strong).

As in the WT, PGAM levels were higher in immunoblot analysis when using the J23119 promoter than the J23101 promoter in the Δ*phaEC* background, as well as the predicted PGAM flux (Supplementary Figure S1, Figure 3H). The Δ*phaEC*_*pgam_s_* strain tended to excrete higher amounts of metabolite than the Δ*phaEC*_*pgam_m_* strain and showed lower glycogen levels compared to the WT, indicating a stronger impact on the carbon flux (Figure 3D–G), and was therefore used for further modifications.

**Figure 3.**
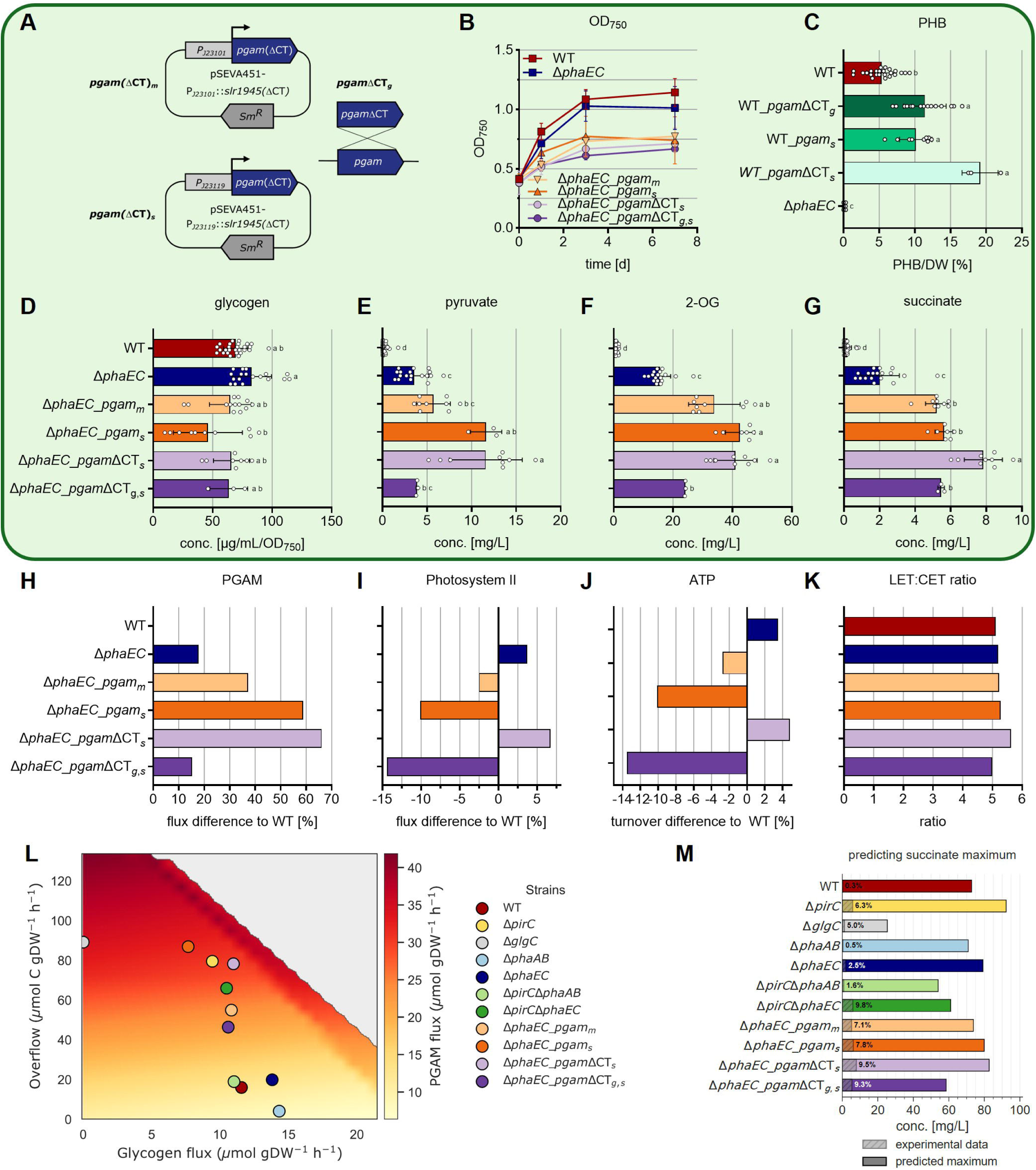
Effect of introducing the C-terminally deleted PGAM variant on the carbon flow. (A) Schematic overview of the generated strains, including *pgam*(ΔCT) overexpression under the J23101 or J23119 promoter from a replicative plasmid, or genomic exchange of *pgam* for *pgam*ΔCT. Cell cultures were shifted to nitrate-free medium, adjusted to OD_750_ 0.4, and cultivated under shaking and continuous light. Optical density was monitored over time under nitrogen starvation (B). After 7 d of nitrogen starvation, PHB (C), glycogen (D), and select extracellular metabolites (E–G) were quantified. Statistical analysis was performed using the Brown-Forsythe and Welch ANOVA with Dunnett’s T3 multiple comparisons test. Groups sharing the same letter are not significantly different (*P* < 0.05). (H–K) Predicted metabolic fluxes for PGAM, photosystem II, ATP turnover and LET:CET ratio. (L) Minimum PGAM flux required for each combination of glycogen flux and carbon overflow at the mean growth rate of the growing strains (0.00254 h⁻¹) and with HCO₃⁻ and photon uptake limited to the maximum values observed across strains. (M) Observed succinate excretion from experimental data versus the models’ predicted maximum at each strain’s individual growth rate and uptake limits.

We previously showed that substitution of native PGAM with a PGAM variant that lacks the C-terminus (PGAMΔCT) leads to higher PHB levels during nitrogen starvation, indicating a redirected carbon flux toward lower glycolysis (Orthwein et al., 2025). We used three strategies to introduce PGAMΔCT: (1) genomic substitution of native PGAM with PGAMΔCT (WT_*pgam*ΔCT*_g_* or

Δ*phaEC*_*pgam*ΔCT*_g_*), (2) plasmid-based overexpression of PGAMΔCT under the strong J23119 promoter (WT_*pgam*ΔCT*_s_* or Δ*phaEC*_*pgam*ΔCT*_s_*), and (3) a combination of both genomic substitution of native PGAM with PGAMΔCT and plasmid-based PGAMΔCT overexpression (Δ*phaEC*_*pgam*ΔCT*_g,s_*) (see Figure 3A).

To analyze the resulting strains, cell cultures were shifted as before to nitrogen-deficient BG_11_^0^ medium and adjusted to an optical density (OD_750_) of 0.4 (Figure 2A). After cultivation for seven days under nitrogen depletion, extracellular metabolites, glycogen, and PHB were quantified.

Genomic deletion of the C-terminus of the chromosomal *pgam* in the WT led to higher PHB accumulation than the WT, as seen before (Orthwein et al., 2025), although the excretion of the tested metabolites was as low as in the WT, with only 2-OG excretion elevated ∼3-fold compared with the WT, when normalized to optical density (Supplementary Figure S3). In the Δ*phaEC* background, genomic deletion of the C-terminus of *pgam* did not increase extracellular metabolite accumulation relative to the Δ*phaEC* single mutant, only normalized to optical density, 2-OG and succinate concentration were slightly higher (Supplementary Figure S3). However, the final biomass increase before reaching the stationary phase following nitrogen step-down appeared to be impaired. This phenotype may reflect a metabolic burden associated with the elevated PGAM activity of this variant and may interfere with the transition to cell-cycle arrest. It further raises the possibility that carbon-flux changes occurred in the Δ*phaEC*_*pgam*ΔCT*_g_* strain, but these changes were not captured by the present analysis.

Overexpressing the PGAMΔCT variant with the strong promoter on a replicative plasmid in the WT led to a higher, albeit non-significant, accumulation of PHB compared to the WT_*pgam_s_* and WT_*pgam_g_,* hinting at stronger carbon flux toward lower glycolysis (Figure 3C). Interestingly, metabolite excretion from WT_*pgam*ΔCT*_s_* was lower than from WT_*pgam_s_*, which might be explained by the higher PHB accumulation (Supplementary Figure S3).

Finally, combining both modifications in the Δ*phaEC*_*pgam*ΔCT*_g,s_* strain increased the final biomass before stationary phase was reached (Figure 3B). A similar level of glycogen accumulated in this strain and Δ*phaEC*_*pgam_s_* and Δ*phaEC*_*pgam*ΔCT*_s_*, although the excretion of all tested metabolites was lower, with pyruvate and 2-OG excretion nearly halved. Only succinate excretion reached a comparable level to Δ*phaEC*_*pgam_s_* (∼6 mg/L).

To further increase succinate excretion, two approaches previously described by Durall et al. (2021) were tested. The first approach was treatment with 2-thenoyltrifluoroacetone (TTA), an inhibitor of the succinate dehydrogenase, which should prevent the oxidation of succinate to fumarate and cause higher excretion of the accumulating succinate. The second approach combined overexpression of PGAMΔCT in the Δ*phaEC* background with overexpression of the isocitrate lyase from *E. coli*, which provides an additional route to succinate. Neither approach increased succinate excretion in our experimental setup (Supplementary Figure S4 and Supplementary Figure S5).

To evaluate how much each genetic modification altered the carbon flux through PGAM, and whether this was accompanied by changes in photosynthetic activity, we compared the simulated fluxes of the PGAM-overexpressing strains with the WT (Figure 3H). PGAM flux had the highest increase in the Δ*phaEC*_*pgam_m_* (37%), Δ*phaEC*_*pgam_s_* (59%), and Δ*phaEC*_*pgam*ΔCT*_s_* (66%) strains relative to WT. In contrast, the Δ*phaEC*_*pgam*ΔCT*_g,s_* strain showed only 15% change in PGAM flux. However, these increases were not accompanied by higher light-driven flux. Photosystem II flux decreased between 3 and 14% in Δ*phaEC*_*pgam_m,_*, Δ*phaEC*_*pgam_s_* and Δ*phaEC*_*pgam*ΔCT*_g,s_* strains, whereas the Δ*phaEC*_*pgam*ΔCT*_s_* strain was 7% higher (Figure 3I). ATP turnover followed a similar pattern, decreasing by 3%, 10%, and 13% in the Δ*phaEC*_*pgam_m_*, Δ*phaEC*_*pgam_s_,* and Δ*phaEC*_*pgam*ΔCT*_g,s_* strains, respectively, while increasing by 5% in the Δ*phaEC*_*pgam*ΔCT*_s_* strain compared to the WT (Figure 3I). The LET:CET ratio remained largely unchanged, with a value of 4.5 in the Δ*phaEC,* Δ*phaEC_pgam_m_* and Δ*phaEC*_*pgam_s_* strains, while Δ*phaEC*_*pgam*ΔCT*_s_*and Δ*phaEC*_*pgam*ΔCT*_g,s_* showed ratios of 4.9 and 4.2, respectively (Figure 3K).

Since the higher PGAM flux was not accompanied by higher light-driven flux, we asked whether PGAM flux depends on glycogen storage or on the carbon exported as overflow. Mapping the minimum required PGAM flux against glycogen flux and downstream overflow revealed that the flux was primarily determined by the amount of carbon exported (Figure 3L). The minimum required PGAM flux increased steadily with overflow, ranging from approximately 7 µmol gDW⁻¹ h⁻¹ at low overflow to approximately 40 µmol gDW⁻¹ h⁻¹ at the highest overflow levels. The strains were distributed along this overflow gradient. The WT and the Δ*phaAB*, Δ*phaEC*, and Δ*pirC*Δ*phaAB* mutants exhibited low overflow, below 20 µmol C, and occupied the low-PGAM flux region. In contrast, the high metabolite excretion strains, Δ*pirC*, Δ*phaEC*_*pgam_s_*, Δ*phaEC*_*pgam*ΔCT_s_, and Δ*glgC*, exhibited metabolite excretion of 80–90 µmol C and required PGAM fluxes of approximately 30–35 µmol gDW⁻¹ h⁻¹. Notably, Δ*glgC*, which lacks glycogen synthesis, was positioned at the left edge of the flux space while exhibiting the highest metabolite excretion among the analyzed strains. Together, these results indicate that redirecting carbon towards downstream products increased PGAM flux required to sustain the resulting metabolic state, suggesting that PGAM capacity can become limiting in strains with high carbon export.

To estimate the theoretical maximum succinate excretion, we blocked glycogen and PHB synthesis, as well as pyruvate and 2-OG excretion, so that all available carbon could be directed towards succinate. For each strain, we then maximized the succinate excretion rate with its growth rate, HCO₃⁻ and photon uptake rate fixed at the strain-specific values, leaving all other exchange fluxes unconstrained. To compare these rates with the experimentally observed values, we converted the maximum succinate flux of each strain into a concentration (mg/L) using its mean OD₇₅₀ on day 7 (Figure 3M). The model-predicted maximum ranged from ∼25.4 mg/L in Δ*glgC* to ∼92.3 mg/L in Δ*pirC*, whereas the observed concentrations ranged from 0.19 to ∼8 mg/L, corresponding to only 0.3–9.9% of the respective maximum across all strains. WT, Δ*phaAB*, and Δ*pirC*Δ*phaAB* were furthest from their respective theoretical maxima, reaching less than 2% of their maximum capacity. Δ*pirC* and Δ*phaEC_pgam_s_* reached 6.3% and 7.8%, respectively, while the strains with the highest fraction of their theoretical maximum, Δ*phaEC_pgam*ΔCT*_s_*, Δ*pirC*ΔphaEC, and Δ*phaEC_pgam*ΔCT*_g,s_*, reached 9.3–9.9%. Thus, the best-performing strains already reached almost 10% of the theoretical maximum, which shows that the engineered strains channel a notable share of the available carbon toward succinate excretion instead of other carbon sinks.

### 3.3 Nitrogen fade-out allows biomass formation and succinate excretion

Biomass formation for bioproduction is crucial when the desired product, such as succinate, is part of the primary metabolism. Since producer strains with modified PGAM expression formed less biomass than the WT when shifted to nitrate-free medium, an alternative cultivation method was tested to allow the cell culture to accumulate more biomass before nitrogen starvation set in. For this, cell cultures were grown to an optical density (OD_750_) ∼1 and then adjusted to OD_750_ 0.2 in BG_11_ medium containing only 3 mM NaNO_3_ (Zini et al., 2026). Under these conditions, cells take up the nitrate over the first four days and gradually transition into nitrogen starvation. After 14 days in nitrogen starvation (18 days total), samples were taken for quantification of glycogen, PHB, and extracellular metabolites (see Figure 4A).

**Figure 4.**
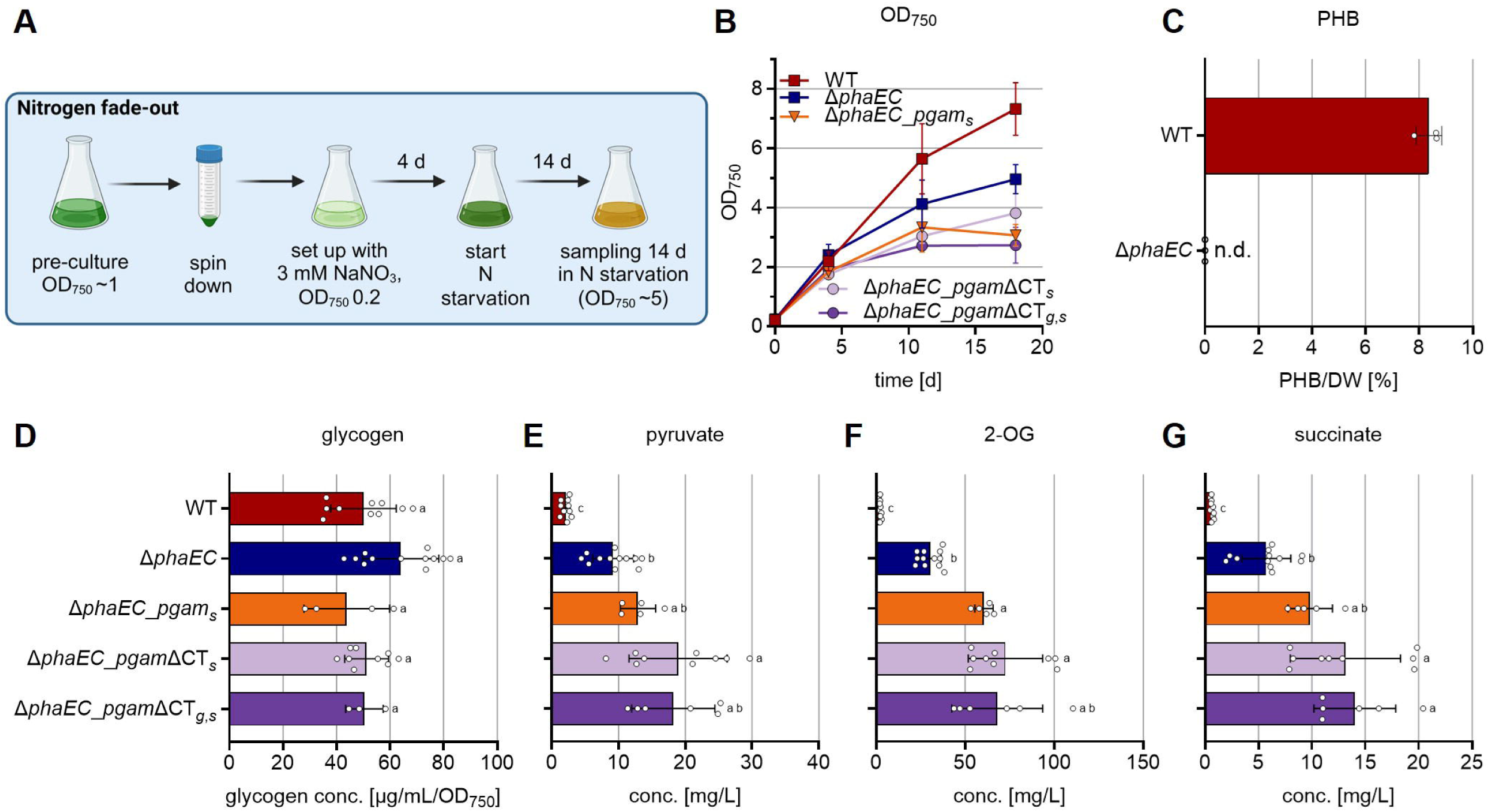
Nitrogen fade-out cultivation increases biomass accumulation and enhances metabolite excretion. (A) Experimental setup: cell cultures were grown to OD_750_ ∼1 and adjusted to OD_750_ 0.2 in BG_11_ medium containing only 3 mM NaNO_3_. Over the first four days, the cells take up the nitrate and fade into nitrogen starvation. OD_750_ was measured over time (B). After 14 days under nitrogen starvation (18 d total), samples were taken for the quantification of PHB (C), glycogen (D), and select extracellular metabolites (E–G). Statistical analysis was performed using the Brown-Forsythe and Welch ANOVA with Dunnett’s T3 multiple comparisons test. Groups sharing the same letter are not significantly different (*P* < 0.05).

This cultivation method resulted in higher biomass formation compared to the nitrogen down-shift method (Figure 4B). While the WT reached up to OD_750_ 7, the Δ*phaEC* mutant formed less biomass (OD_750_ ∼5) on day 18. This was unexpected, since the mutant did not show impaired growth in the nitrogen down-shift experiment. PGAM overexpression in the *phaEC* deletion background reduced the growth further to OD_750_ ∼3, which is nevertheless ∼4-fold higher than the corresponding biomass reached in the nitrogen down-shift experiment. Regarding PHB accumulation during nitrogen fade-out, the WT accumulated 8% PHB over dry weight (PHB/DW), and glycogen concentration remained similar across all strains (Figure 4C, D). Interestingly, the overall concentration of excreted metabolites was higher than in the nitrogen down-shift experiment (compare Figure 3/Figure 4E–G). All the PGAM or PGAMΔCT overexpressing strains in the Δ*phaEC* background excreted similar levels of each metabolite (pyruvate ∼18 mg/L, 2-OG ∼65 mg/L, succinate ∼14 mg/L). Among these, Δ*phaEC*_*pgam*ΔCT*_s_* and Δ*phaEC*_*pgam*ΔCT*_g,s_* reached the highest concentrations, corresponding to 1.6-fold and 2.6-fold increases, respectively, relative to the excretion under the nitrogen down-shift cultivation (compare Figure 3/Figure 4G). In comparison, the WT excreted ∼2 mg/L pyruvate and 2-OG each, and ∼0.6 mg/L succinate (nitrogen down-shift: ∼0.2 mg/L, ∼2.2 mg/L, and ∼0.2 mg/L, respectively).

In conclusion, the nitrogen fade-out cultivation enabled the best-performing strains, Δ*phaEC*_*pgam*ΔCT*_s_* and Δ*phaEC*_*pgam*ΔCT*_g,s_,* to achieve ∼4-fold higher biomass and up to ∼2.6-fold higher succinate concentration.

## 4 Discussion

The phosphoglycerate mutase PGAM converts 3-PG to 2-PG and is inhibited by the small regulatory protein PirC under nitrogen starvation, which leads to glycogen accumulation (Orthwein et al., 2021). A PGAM-ON state, established by deleting *pirC* or overexpressing PGAM, directs carbon toward lower glycolysis (Becker et al., 2026). However, since combining *pirC* deletion with PGAM overexpression did not further increase metabolite excretion under nitrogen starvation, we hypothesized that additional carbon sinks might be limiting flux redirection and therefore tested other deletion backgrounds in this study.

### 4.1 Blocking carbons sinks alters carbon flux

Glycogen deletion is known to trigger overflow metabolism in nitrogen-starved *Synechocystis* (Gründel et al., 2012; Cano et al., 2018; Alford et al., 2025). In line with this, the Δ*glgC* mutant excreted the most pyruvate of the single deletion strains (Figure 2E).

Overflow metabolism in PHB-deficient strains had been suggested but had not been investigated before (Koch et al., 2019). The Δ*phaEC* mutant excreted less organic acids than Δ*pirC* but considerably more than the WT (Figure 2E–G). Unexpectedly, the Δ*phaAB* mutant, also unable to produce PHB, showed WT behavior. Moreover, *phaAB* deletion lowered excretion of 2-oxoglutarate (2-OG) and succinate in the Δ*pirC* background. Investigating alternative routes of carbon in the Δ*phaAB* strain showed that neither acetate nor lactate were excreted in detectable amounts, nor did membrane fatty acid synthesis increase. These results indicate that the deletion of *phaAB* may lead to a blockage downstream of pyruvate, hindering carbon flux towards the TCA cycle, possibly due to feedback regulation.

Membrane lipid quantification further showed higher membrane lipid content in the Δ*pirC*, Δ*phaEC* and Δ*pirC*Δ*phaEC* strains than in the WT (Figure 2H). In these strains, membrane lipid synthesis might serve as an alternative carbon sink in the absence of PHB, as it was suggested by Shajil Das et al. (2026). Since the Δ*pirC* and Δ*pirC*Δ*phaEC* strains had impaired biomass accumulation under nitrogen starvation (Figure 2B), the lipid content may also increase due to missing dilution by cell division, as suggested by Kobayashi et al. (2020), and besides, this indicates that PirC might have regulatory roles beyond PGAM inhibition that could contribute to this and other impairments when *pirC* is deleted (Figure 2B).

### 4.2 PGAMΔCT variant alters the carbon flow further

PGAM with a deleted C-terminus (PGAMΔCT) has previously been shown to be less inhibited by PirC and more active *in vitro* (Orthwein et al., 2025). Unexpectedly, genomic replacement of the native PGAM by PGAMΔCT did not increase metabolite excretion in the WT or Δ*phaEC* background compared to Δ*phaEC*. Instead, the PGAM variant may cause a metabolic burden, as suggested by reduced biomass formation in the Δ*phaEC* background (Supplementary Figure S3). Overexpression of PGAMΔCT on a replicative plasmid increased PHB production in the WT, but in the Δ*phaEC* background, excretion levels were similar to those with overexpression of native PGAM, with only a small increase in succinate excretion (Figure 3B–G). This suggests that the valve was already nearly maximally open.

Since growth was impaired in all PGAM-overexpressing Δ*phaEC* strains, a high flux through lower glycolysis during nitrogen starvation seems to come at a cost for the cell, likely limiting the achievable excretion (Figure 3B). In addition, when overexpressing PGAM, we observed higher levels of PirC under nitrogen starvation (Supplementary Figure S1). This could also counteract the engineered carbon flux (Becker et al., 2026), highlighting again the complex and tight regulation of the PGAM-PirC valve. Together, these results indicate that the Δ*phaEC*-based producer strains had reached their maximum potential for flux redirection through PGAM-PirC valve manipulation alone.

### 4.3 Metabolic modeling predicts a high demand of PGAM flux for metabolite excretion

Constraining the genome-scale model with the measured growth rates and metabolite concentrations showed that the increased excretion of the engineered strains places a high demand on PGAM flux, which is met by a redistribution of intracellular carbon rather than by an increased energy supply. PGAM flux increased by up to 41% across the excreting strains, while photosystem II flux and ATP turnover remained close to WT levels in the Δ*pirC*, Δ*phaAB* and Δ*phaEC* deletion strains, and were similar in the PGAM(CT) overexpressing strains (Figure 2M). Thus, the additional carbon passing through lower glycolysis results from a redistribution of intracellular carbon rather than an increase in light-driven flux. These results are consistent with the largely unchanged energy and redox states previously reported for glycogen-altered and Δ*pirC* mutants (Alford et al., 2025), suggesting that overflow metabolism may restore the cellular energy state. Notably, the Δ*glgC* and Δ*pirC*Δ*phaEC* strains, with the highest excretion per cell, also exhibited the lowest electron flow and limited biomass accumulation. This agrees with the reported arrest of biomass accumulation and redirection of fixed carbon to organic acids in Δ*glgC* under nitrogen deficiency (Carrieri et al., 2012), and further supports the choice of Δ*phaEC* as chassis.

The minimum PGAM flux required to sustain a given growth rate increased with the amount of carbon exported as overflow, but not with glycogen synthesis (Figure 3L). Closing a carbon sink such as PHB or glycogen synthesis may therefore raise the demand for PGAM flux, so that sink deletion and increased PGAM activity could be complementary strategies. This interpretation is consistent with the observation that PGAM flux increased both upon relief of PirC-mediated inhibition and upon removal of the PHB sink, as well as with its increase with promoter strength in the Δ*phaEC* background. The only strain that did not show an increase in PGAM flux with altered PGAMΔCT expression, Δ*phaEC*_*pgam*ΔCT*_g,s_*, also exhibited lower excretion of all metabolites except succinate, further supporting this relationship. The same framework may explain why PGAM overexpression did not improve excretion in the Δ*pirC* background (Becker et al., 2026): since this strain already operates in a region of high PGAM demand, carbon availability may be more limiting than PGAM activity itself.

Whether carbon availability limits succinate production can be assessed by comparing the observed excretion with the maximum predicted by the model. It predicts which succinate concentration a strain could excrete if all the carbon it fixes were routed to succinate. In the best-performing strains, close to 10% of carbon was excreted as succinate instead of remaining in other sinks (Figure 3M). The three measured excretion products, pyruvate, 2-OG and succinate, together accounted for roughly three-quarters of this theoretical maximum on a carbon basis, with the remaining carbon directed towards the intracellular sinks glycogen and PHB. The limitation therefore lies less in the carbon available for excretion than in its distribution between these sinks. The largest of them, glycogen synthesis and 2-OG, are difficult to remove: the Δ*glgC* mutant barely accumulates biomass, and we failed to obtain a strain with ICL overexpression producer strain to redirect 2-OG to succinate excretion. It would therefore be crucial to suppress the competing excretion of pyruvate and 2-OG in further studies to increase succinate excretion. This would require the elucidation of the excretion pathway for these organic acids in *Synechocystis*, so that succinate export could be enhanced and pyruvate and 2-OG export reduced by targeted modifications.

These interpretations must also be considered within the model’s limitations. While nitrogen starvation is inherently a time-dependent process, the simulations do not account for metabolic regulation or dynamics. They also do not resolve intracellular redox pools, which may be relevant in the PHB-deficient strains because PHB synthesis has been proposed to act as a redox sink for excess NADPH (Hauf et al., 2013). Time-resolved genome-scale models of *Synechocystis* have been developed for the diurnal cycle (Sarkar et al., 2019), and dynamic flux balance analysis incorporating time-resolved measurements, together with direct measurements of intracellular fluxes, for example through ¹³C labelling (Hendry et al., 2017), will therefore be needed to test these interpretations and identify the constraints governing carbon redistribution during starvation.

### 4.4 Additional approaches to increase succinate excretion

Two approaches from Durall et al. (2021) did not increase succinate excretion under our conditions: inhibition of succinate dehydrogenase by 2-thenoyltrifluoroacetone (Supplementary Figure S4) and overexpression of *E. coli* isocitrate lyase (ICL) combined with PGAM overexpression and PHB deletion (Supplementary Figure S5). In the ICL strain, PGAM overexpression was not observed, although the PGAM overexpression construct was present (Supplementary Figure S4), which suggests that the combination of ICL and PGAM overexpression in the same cell was not tolerated and only the cells with downregulated PGAM expression took over. Further possible reasons are that the P*_pbsA_*_hybrid_ promoter was too strong, such that ICL may compete too strongly with the isocitrate dehydrogenase of the TCA cycle. Moreover, glyoxylate, which is formed together with succinate when ICL cleaves isocitrate, may accumulate and cause detrimental effects in the cell. In addition, Durall et al. (2021) expressed ICL in a strain that also had a second copy of the gene coding for the phosphoenolpyruvate carboxylase. This additional supply of oxaloacetate may help to sustain the TCA cycle when isocitrate is diverted by ICL and was absent in our strains. Differences in cultivation and genetic background may also have contributed to the observed phenotypic differences.

### 4.5 Cultivation strategy as a major lever

Since no further genetic modification was able to increase succinate excretion, the cultivation method was optimized instead. Nitrogen fade-out cultivation based on Zini et al. (2026) yielded about a 4-fold higher biomass than the nitrogen down-shift (Effect of introducing the C-terminally deleted PGAM variant on the carbon flow. (A) Schematic overview of the generated strains, including *pgam*(ΔCT) overexpression under the J23101 or J23119 promoter from a replicative plasmid, or genomic exchange of *pgam* for *pgam*ΔCT. Cell cultures were shifted to nitrate-free medium, adjusted to OD750 0.4, and cultivated under shaking and continuous light. Optical density was monitored over time under nitrogen starvation (B). After 7 d of nitrogen starvation, PHB (C), glycogen (D), and select extracellular metabolites (E–G) were quantified. Statistical analysis was performed using the Brown-Forsythe and Welch ANOVA with Dunnett’s T3 multiple comparisons test. Groups sharing the same letter are not significantly different (*P* < 0.05). (H–K) Predicted metabolic fluxes for PGAM, photosystem II, ATP turnover and LET:CET ratio. (L) Minimum PGAM flux required for each combination of glycogen flux and carbon overflow at the mean growth rate of the growing strains (0.00254 h⁻¹) and with HCO₃⁻ and photon uptake limited to the maximum values observed across strains. (M) Observed succinate excretion from experimental data versus the models’ predicted maximum at each strain’s individual growth rate and uptake limits.

Figure 4B) and increased succinate titers in the two best-performing strains by 1.6- and 2.6-fold (Figure 3/Effect of introducing the C-terminally deleted PGAM variant on the carbon flow. (A) Schematic overview of the generated strains, including *pgam*(ΔCT) overexpression under the J23101 or J23119 promoter from a replicative plasmid, or genomic exchange of *pgam* for *pgam*ΔCT. Cell cultures were shifted to nitrate-free medium, adjusted to OD750 0.4, and cultivated under shaking and continuous light. Optical density was monitored over time under nitrogen starvation (B). After 7 d of nitrogen starvation, PHB (C), glycogen (D), and select extracellular metabolites (E–G) were quantified. Statistical analysis was performed using the Brown-Forsythe and Welch ANOVA with Dunnett’s T3 multiple comparisons test. Groups sharing the same letter are not significantly different (*P* < 0.05). (H–K) Predicted metabolic fluxes for PGAM, photosystem II, ATP turnover and LET:CET ratio. (L) Minimum PGAM flux required for each combination of glycogen flux and carbon overflow at the mean growth rate of the growing strains (0.00254 h⁻¹) and with HCO₃⁻ and photon uptake limited to the maximum values observed across strains. (M) Observed succinate excretion from experimental data versus the models’ predicted maximum at each strain’s individual growth rate and uptake limits.

Figure 4G). This shows that bioprocess optimization can be as important as strain engineering. Because the gain resulted from higher biomass and not from higher excretion per OD, cultivation should be further improved to also increase productivity, which is lower in the nitrogen fade-out experiment. Unexpectedly, the Δ*phaEC* mutant reached lower biomass than the WT in the nitrogen fade-out cultivation, although it showed no growth impairment in nitrogen down-shift, and PGAM overexpression reduced growth further. Although the physiological role of PHB remains unclear, these results might indicate that PHB synthesis contributes to fitness during a gradual transition into nitrogen limitation.

### 4.6 Broader context and significance

While the succinate titer achieved here remains modest compared to established heterotrophic producers such as *E. coli* and below the highest titers reported for *Synechocystis*, the incremental gains from combining valve engineering with carbon sink deletion and improved cultivation still gave insight into the complex regulation of metabolism in *Synechocystis* (Ahn et al., 2016; Durall et al., 2021). Our work shows that metabolic engineering can lead to unexpected regulatory feedbacks in the complexity of the metabolism. Given that succinate serves as a precursor for a range of four-carbon chemicals with broad industrial application, and that cyanobacterial production carries the added benefit of a negative carbon footprint, even incremental improvements of this kind contribute meaningfully to establishing *Synechocystis* as a viable, if currently non-competitive, production chassis. Therefore, it is of great importance to gain a better understanding of the organism’s metabolism and its adjustment to metabolic changes. Several directions could further improve succinate production in this system. Beyond continued optimization of cultivation conditions, identifying a dedicated succinate exporter is crucial. A succinate exporter could be fine-tuned to increase the excretion of succinate. Combining enhanced succinate export with blocking pyruvate and 2-OG excretion could help overcome a potential excretion bottleneck to progress with *Synechocystis* as a green cell factory.

## 5 Conclusion

This study shows that succinate excretion in *Synechocystis* sp. PCC 6803 depends on how carbon is partitioned between storage, growth, and excretion, and that this partitioning can be shifted by combining genetic and cultivation strategies. Blocking the final step of PHB synthesis (Δ*phaEC*) triggered overflow metabolism, whereas blocking the first two steps (Δ*phaAB*) did not, indicating that the position of the block within a pathway matters as much as the choice of carbon sink. Opening the PGAM-PirC valve by PGAM overexpression in the Δ*phaEC* background further increased succinate excretion, whereas overexpression of the C-terminally truncated PGAM variant added only limited benefit. Genome-scale simulations indicate that the higher excretion of the engineered strains did not require a greater energy supply but was compatible with a redistribution of intracellular carbon through PGAM. Nitrogen fade-out cultivation increased biomass and total succinate titers compared with the nitrogen down-shift, although succinate per optical density was lower. Overall, further research is required on the mechanism of overflow metabolism to guide the rational design of cyanobacterial production strains.

## 7 Author contributions

N.B.: Writing-original draft, review & editing, Investigation, Formal Analysis, Visualization, Methodology, Conceptualization; A.L.R.: Writing-original draft, review & editing, Software, Investigation, Visualization, Methodology; D.M.: Investigation; A.K.: Investigation; A.Z.: Investigation, Writing - review & editing; K.G.: Investigation; P.D.: Funding acquisition, Writing-review & editing; N.T.: Writing-review & editing, Methodology, Funding acquisition; K.F.: Writing-review & editing, Supervision, Conceptualization, Funding acquisition

## 9 Acknowledgments

The authors acknowledge Dr. Daniel Buchner and Björn Spranglewski from the Center for Applied Geoscience, University of Tübingen, for the quantification of acetate and lactate. For language and readability, Claude (Claude Opus 5.5, Anthropic) was used, and all output was reviewed and edited by the author, who takes full responsibility for the content in this work. We also thank Libera Lo Presti, Cluster of Excellence “Controlling Microbes to Fight Infections”, University of Tübingen, for the revision of the manuscript.

## 10 Data availability statement

All computational analyses can be found in the GitHub repository https://github.com/Toepfer-Lab/PGAM-PirC-Synechocystis.

