## Supplementry_Material for "Integrating metabolic engineering and computational modelling of carbon partitioning at the PGAM-PirC valve and PHB sink for increased succinate excretion in S*ynechocystis* sp. PCC 6803"

Supplementary Material

### 1 Supplementary Methods

#### 1.1 Genetic engineering of isocitrate lyase overexpression

For plasmid pNB212, a gene block containing the promoter P*_psbA_*_hybrid_ and a codon-optimized *aceA* isocitrate lyase from *E. coli* (JCat, (Grote et al., 2005) was chemically synthesized by BioCat GmbH (Heidelberg, Germany) and inserted into the backbone plasmid pSEVA651 using primer NB086-89 and Gibson assembly. The promoter P*_psbA_*_hybrid_ was designed by Phillipp Fink et al. (2026, under revision) to comprise the constitutive *pbsA* promoter under the control of the TetR repressor, which is itself under the control of the *nirA* promoter. The *nirA* promoter is active when nitrate is available and leads to the production of TetR, which inhibits P*_psbA_* in the P*_psbA_*_hyrid_ construct. Hence, under nitrogen depletion, P*_psbA_* is active but can also be activated by adding 800 ng/mL tetracycline to the cell culture.

The plasmid pNB213 was constructed to monitor promoter activity using fluorescence as a readout. Therefore, the *aceA* gene in pNB212 was replaced with an *egfp* gene using Gibson Assembly and the primers NB096-99 (Gibson et al., 2009).

Plasmid purification and sequencing was done as described in Materials and Methods.

The plasmids were introduced into *Synechocystis* via electroporation as described previously (Becker et al., 2026).

#### 1.2 Fluorescence quantification in the plate reader

To monitor fluorescence, a TECAN Spark Multiplate reader (Tecan Group AG, Männedorf, Switzerland) was used. Therefore, cell culture (200 µL diluted appropriately) was placed in technical duplicates in a transparent or black chimney 96-well plate for OD_750_ measurement or fluorescence measurement (gain 150; eGFP fluorescence: excitation 485 nm, emission 525 nm, 20 nm bandwidth), respectively. Values were normalized by subtracting the background of the corresponding control strain and by OD_750_.

### 2 Supplementary Figures and Tables

#### 2.1 Supplementary Figures

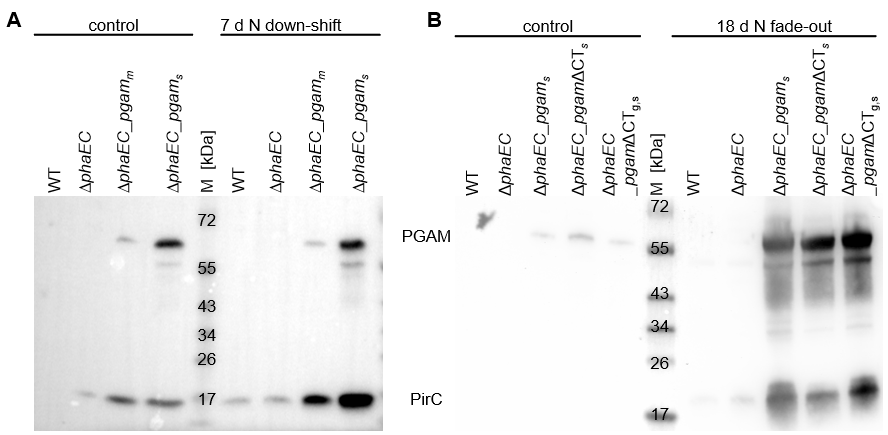

Supplementary Figure S1.

Immunoblots against PGAM and PirC. PGAM and PirC levels under vegetative conditions (control) and after 7 days of nitrogen downshift (A), as well as after 18 days of nitrogen fade-out (B).

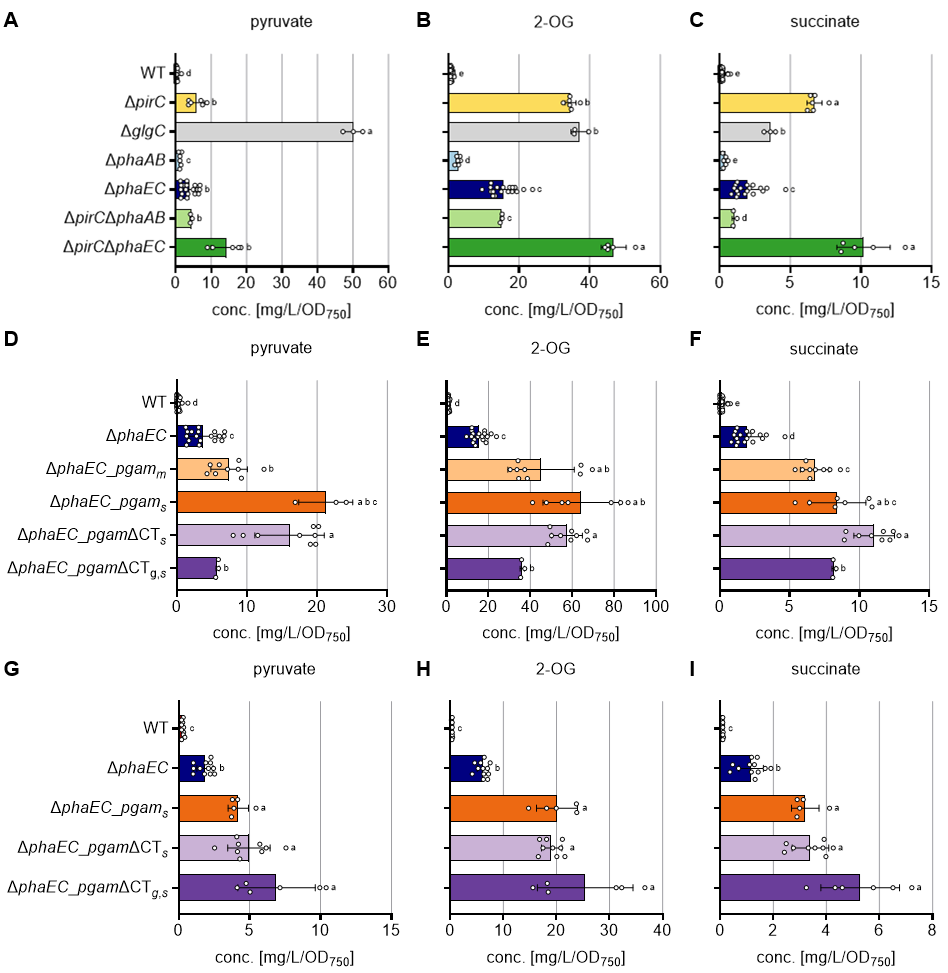

Supplementary Figure S2.

Excreted metabolite concentration normalized to optical density. (A-C) See Figure 2F−H. (D−F) See Figure 3E−‍G. (G−I) See Figure 4E−G. Statistical analysis was performed using the Brown-Forsythe and Welch ANOVA with Dunnett's T3 multiple comparisons test. Groups sharing the same letter are not significantly different (*P* < 0.05).

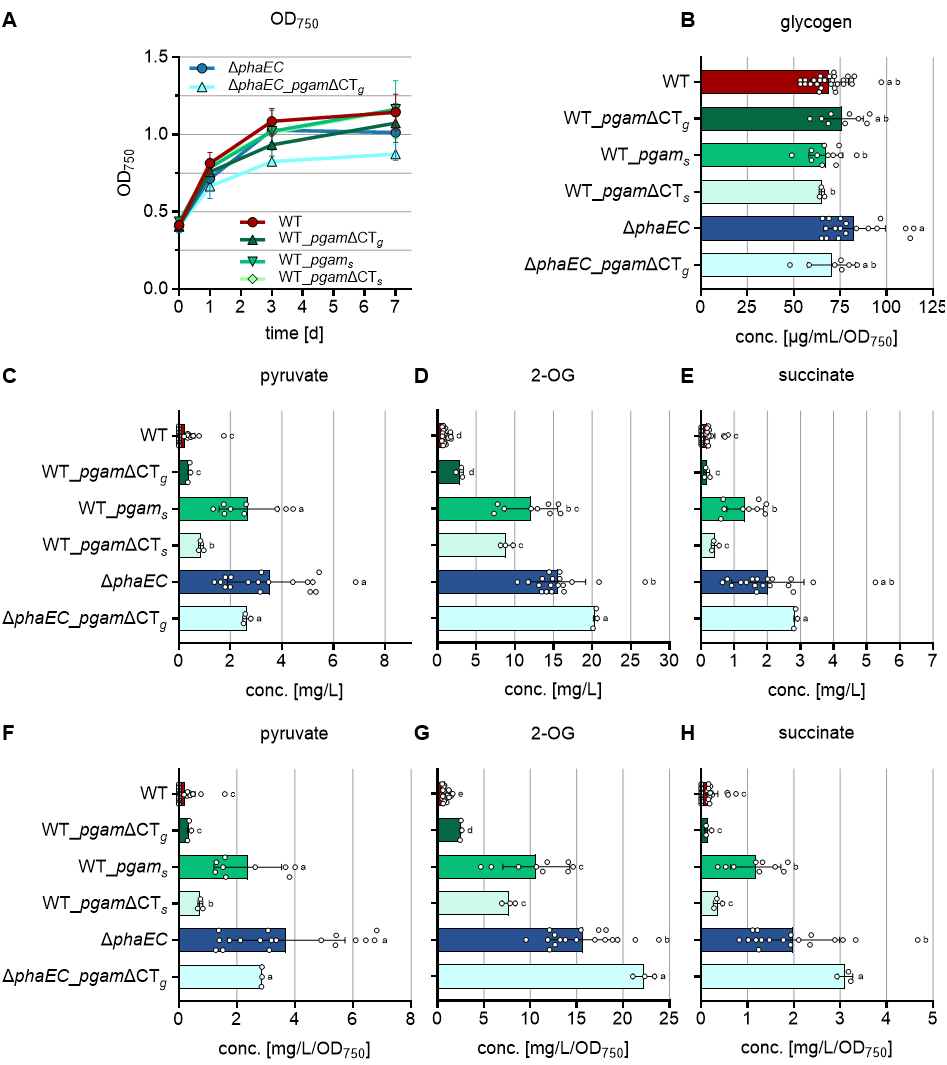

Supplementary Figure S3.

Effect of PGAM(ΔCT) under the strong promoter J23119 in the WT and substitution of genomic PGAM with PGAMΔCT in WT and Δ*phaEC* background. (A) Experimental setup: cell cultures were grown to OD_750_ ~1 and adjusted to OD_750_ 0.2 in BG_11_ medium containing only 3 mM NaNO_3_. Over the first four days, the cells take up the nitrate and fade into nitrogen starvation. OD_750_ was measured over time (B). After 14 days under nitrogen starvation (18 d total), samples were taken for the quantification of glycogen (B), and extracellular metabolite concentrations (C−E) normalized to OD_750_ (F−H). Statistical analysis was performed using the Brown-Forsythe and Welch ANOVA with Dunnett's T3 multiple comparisons test. Groups sharing the same letter are not significantly different (*P* < 0.05).

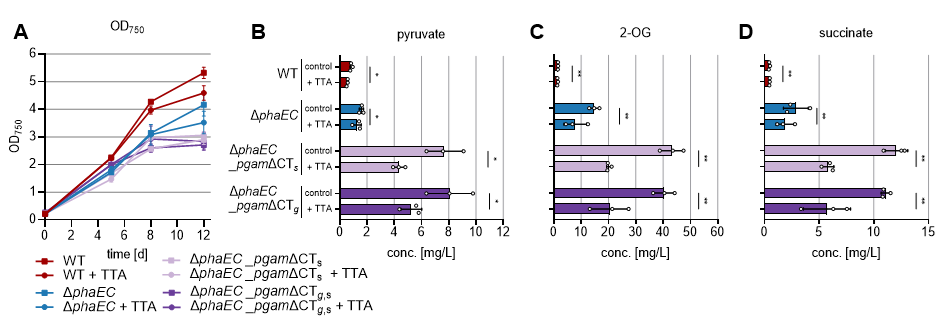

Supplementary Figure S4.

The succinate dehydrogenase inhibitor 2-thenoyltrifluoroacetone (TTA) lowered succinate excretion during the nitrogen fade-out experiment. To analyze the effect of TTA, cell cultures were grown to OD_750_ ~1 and adjusted to OD_750_ 0.2 in BG_11_ medium containing only 3 mM NaNO_3_ for nitrate fade-out. TTA (1 mM) was added 5 d after cultivation start. OD_750_ was measured over time (A). After 8 days under nitrogen starvation (12 d total), samples were taken for the quantification of extracellular metabolites (B−D). Statistical analysis was performed using the Brown-Forsythe and Welch ANOVA with Dunnett's T3 multiple comparisons test. Groups sharing the same letter are not significantly different (*P* < 0.05).

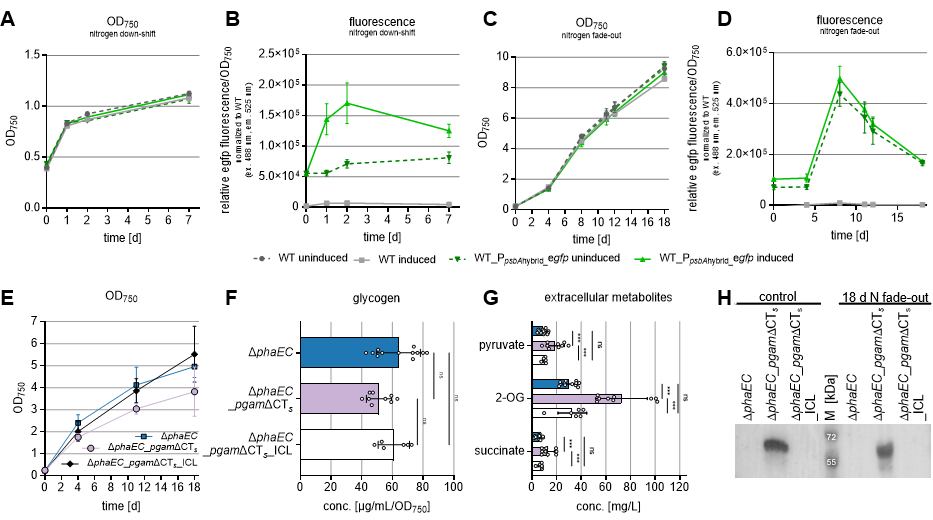

**Supplementary Figure S5.**

Overexpressing isocitrate lyase (ICL) from *E. coli* in Δ*phaEC_pgam*ΔCT*_s_* lowered succinate excretion. To monitor the expression of P*_psbA_*_hybrid_, optical density (OD_750_.) and fluorescence of the WT_P*_psbA_*_hybrid__*egfp* strain were measured overtime in a plate reader upon nitrogen starvation by nitrogen down-shift (A,B) or nitrogen fade-out (C,D). Values were normalized by subtracting the background of the corresponding control strain and by OD_750_. Induction was done by adding 800 ng/mL tetracycline on day 0 or day 4 after nitrogen down-shift or fade-out to the cell culture, respectively, to analyze, if this increases induction further than only nitrogen starvation. To analyze the effect of ICL overexpression in Δ*phaEC_pgam*ΔCT*_s_*, cell cultures were grown to OD_750_ ~1 and adjusted to OD_750_ 0.2 in BG_11_ medium containing only 3 mM NaNO_3_ for nitrate fade-out. OD_750_ was measured over time (E). After 14 days under nitrogen starvation (18 d total), samples were taken for the quantification of glycogen (F) and select extracellular metabolites (G). (H) Immunoblotting against PGAM was performed using samples on day 18. Statistical analysis was performed using the Brown-Forsythe and Welch ANOVA with Dunnett's T3 multiple comparisons test. Groups sharing the same letter are not significantly different (*P* < 0.05).

#### 2.2 Supplementary Tables

Supplementary Table S1. Plasmids used in this study.

| Name | Plasmid, Resistance | Purpose | Source |
| --- | --- | --- | --- |
|  | pSEVA251,  Km^R^ | Control plasmid | (Martinez-Garcia et al., 2015) |
|  | pSEVA451,  Sm^R^ | Control plasmid | (Martinez-Garcia et al., 2015) |
|  | pSEVA651,  Gm^R^ | Control plasmid | (Martinez-Garcia et al., 2015) |
| pNB204 | pSEVA251-P*_J23101_*::*pgam*,  Km^R^ | Overexpression of *slr1945* with J23101 promoter | (Becker et al., 2026) |
| pNB205 | pSEVA251-P*_J23119_*::*pgam*,  Km^R^ | Overexpression of *slr1945* with J23119 promoter | (Becker et al., 2026) |
| pNB208 | pSEVA451-P*_J23101_*::*pgam*ΔCT, Sm^R^ | Overexpression of *slr1945* without C-terminus with J23101 promoter | This study |
| pNB209 | pSEVA451-P*_J23119_*::*pgam*ΔCT, Sm^R^ | Overexpression of *slr1945* without C-terminus with J23119 promoter | This study |
| pTO106 | pUC19-*slr1945∷slr1945*ΔCT Cm^R^ | Substitution of *slr1945* with C-terminus deleted *slr1945* (PGAMΔCT) | (Orthwein et al., 2025) |
| pNB212 | pSEVA651-P*_psbA_*_hybrid_*::aceA*,  Gm^R^ | Overexpression of *aceA* from *E. coli* with codon optimization | This study |
| pNB213 | pSEVA651-P*_psbA_*_hybrid_*::egfp*,  Gm^R^ | *egfp* controlled by P*_psbA_*_hybrid_ to monitor promoter activity | This study |

Supplementary Table S2. Oligonucleotides used for PCR for Gibson assembly (GA) or Site-directed mutagenesis (SDM).

| **Name** | **Sequence** | **Purpose, Source** |
| --- | --- | --- |
| NB042 | aaaagcgcggatcctctagagtcgacctgca | GA, pNB208,  (Becker et al., 2026) |
| NB045 | gtcgactctagaggatccgcgcttttc |  |
| NB046 | ctgtaaagaattcgcgcggcc |  |
| NB047 | ccgcggccgcgcgaattctttacagctagctca  gtcc |  |
| NB062 | agggcggcggatttgtcc | Colony PCR  (https://seva-plasmids.com/backbone-modules-nomenclature/) |
| NB063 | gcggcaaccgagcgttc |  |
| NB075 | cctaggtataatgctagcATCTTTTGCAGACTTT  ATAACTGTAGTGAG | SDM, substitute P*_J23101_* with P*_J23119_* on pNB204,  (Becker et al., 2026) |
| NB076 | actgagctagctgtcaaGAATTCGCGCGGCCG |  |
| NB083 | tagGGATCCTCTAGAGTCGACCTG | SDM, substitute C-terminus of *pgam* with TAG (stop codon), this study |
| NB084 | ATCGATTAAGGTTTTACCAGTCATTTC |  |
| NB086 | gcctaggccgcggccgcgcgaattcttaagcta  ctaaagcgtag | Construction of pSEVA641-P*_psbA_*_*_hybrid_*::*aceA,* overexpression of isocitrate lyase from *E. coli*,  this study |
| NB087 | ggtaccgagctcttagaactgcgattcttc |  |
| NB088 | atcgcagttctaagagctcggtacccggggatc |  |
| NB089 | gaattcgcgcggccgcgg |  |
| NB096 | ATACAAATAAgagctcggtacccgggga | Construction of pSEVA641-P*_psbA_hybrid_*::*egfp*, control plasmid, this study |
| NB097 | CTTTACTCATgatcctcatcctgtctcttgatca  gatc |  |
| NB098 | gatgaggatcATGAGTAAAGGAGAAGAAC |  |
| NB099 | taccgagctcTTATTTGTATAGTTCATCCATGC |  |

Supplementary Table S3. *Synechocystis* strains used in this study.

| **Strain** | **Genotype** | **Source** |
| --- | --- | --- |
| WT | WT glucose-tolerant Tübingen |  |
| WTΔCT | *slr1945∷slr1945*ΔCT::*cm*^R^ | (Orthwein et al., 2025) |
| Δ*pirC* | *sll0944::km^R^* | (Orthwein et al., 2021) |
| Δ*glgC* | *slr1176::cm^R^* | (Zini et al. 2026 (unpublished)) |
| Δ*phaAB* | *slr1993, slr1994:::cm^R^* | (Zini et al. 2026 (unpublished)) |
| Δ*phaEC* | *slr1829*, *slr1830::km^R^* | (Klotz et al., 2016) |
| Δ*pirC*Δ*phaAB* | *sll0944::sm^R^, slr1993/4^R^* | This study |
| Δ*pirC*Δ*phaEC* | *sll0944::sm^R^*, *slr1829*/*30::km^R^* | This study |
| Δ*phaEC_pgam_m_* | *slr1829*/*30::km^R^;* pSEVA451-P*_J23101_*::*pgam,* Sm^R^ | This study |
| Δ*phaEC*_*pgam_s_* | *slr1829*/*30::km^R^;* pSEVA451-P*_J23119_*::*pgam,* Sm^R^ | This study |
| Δ*phaEC*_*pgam*ΔCT*_g_* | *slr1829*/*30::km^R^, slr1945∷slr1945*ΔCT::*cm*^R^ | This study |
| Δ*phaEC*_*pgam*ΔCT_m_ | *slr1829*/*30::km^R^;*  pSEVA451-P*_J23101_*::*pgam*ΔCT, Sm^R^ | This study |
| Δ*phaEC*_*pgam*ΔCT_s_ | *slr1829*/*30::km^R^;*  pSEVA451-P*_J23119_*::*pgam*ΔCT, Sm^R^ | This study |
| Δ*phaEC*_*pgam*ΔCT_g,s_ | *slr1829*/*30::km^R^;*  *slr1945∷slr1945*ΔCT::*cm*^R^;  pSEVA451-P*_J23119_*::*pgam*ΔCT, Sm^R^ | This study |
| WT_P*_psbA_*_hybrid_*_egfp* | pSEVA651-P*_psbA_*_hybrid_*::egfp*, Gm^R^ | This study |
| Δ*phaEC*_*pgam*ΔCT_s__ICL | *slr1829*/*30::km^R^;*  pSEVA451-P*_J23119_*::*pgam*ΔCT, Sm^R^  pSEVA651-P*_psbA_*_hybrid_*::aceA*, Gm^R^ | This study |
